# DreAM-mediated titration of MRTF-SRF signaling promotes cardiomyocyte maturation and ameliorates *LMNA*-related cardiomyopathy

**DOI:** 10.64898/2026.12.14.774053

**Authors:** Jin Liu, Yuhan Yang, Jiting Li, Dajun Quan, Congting Guo, Ze Wang, Yueyang Zhang, Wenchang Nie, Jian Liu, Donghui Zhang, Kai Wang, Kuanhui Xiang, Dongyu Zhao, Yuxuan Guo

**Author notes:** Corresponding authors: Yuxuan Guo, 38 Xueyuan Rd, Haidian, Beijing, China; Dongyu Zhao, 38 Xueyuan Rd, Haidian, Beijing, China. These authors contributed equally to this work (Jin Liu, Yuhan Yang).

## Abstract

**BACKGROUND:** Transcriptional regulators exhibit strong dosage effects in cardiac development, homeostasis and pathogenesis that are difficult to manipulate for therapeutic purposes. For instance, the myocardin-related transcription factors (MRTFs) are co-activators of serum response factor (SRF). Insufficient MRTF-SRF activity drives dilated cardiomyopathy while excessive MRTF-SRF signaling promotes pathological hypertrophy. Intervention of MRTF-SRF signaling by targeting an intermediate therapeutic window is challenging.

**METHODS:** The drug-elicitable alternative splicing module (DreAM) was adopted to titrate the expression levels of constitutively active MRTFA (caMRTFA) by adeno-associated virus (AAV). Neonatal rat ventricular cardiomyocytes (NRVM), human embryonic stem cell-derived cardiomyocytes (hESC-CMs), engineered heart tissues (EHTs) and mice were applied to calibrate the efficacy and safety of tunable AAV-MRTFA expression in the heart.

**RESULTS:** The risdiplam-dependent expression and activity of AAV-DreAM-caMRTFA vectors were validated in NRVMs, hESC-CMs, EHTs and mice. In healthy cardiomyocyte culture in vitro, basal AAV-DreAM-caMRTFA expression promoted cardiomyocyte growth, sarcomere organization, isoform switching and EHT contractility, while excessive DreAM activation compromised these effects. Via RNA-seq and CUT&RUN analysis, AAV-DreAM-mediated caMRTFA expression enhanced SRF binding to chromatin and activated the gene expression program for cardiomyocyte maturation. In wild-type mice, DreAM prevented the adverse effect of conventional AAV-caMRTFA on cardiac pathological hypertrophy, diastolic dysfunction and animal death. In a mouse model of *LMNA*-related cardiomyopathy, risdiplam was titrated to restore MRTFA expression via AAV-DreAM and alleviate cardiac dysfunction and fibrosis. Single-nucleus RNA-seq uncovered partially rescued transcriptional programs of cardiac contractility and metabolism in AAV-DreAM-treated cardiomyocytes. This beneficial effect of DreAM-titrated AAV-caMRTFA was validated in hESC-CMs and EHTs with *LMNA* haploinsufficiency.

**CONCLUSIONS:** The DreAM platform could be leveraged to titrate the expression levels of AAV vectors to enhance the efficacy and safety of cardiac gene therapy. Carefully titrated AAV-DreAM-MRTFA therapy holds the potential to treat *LMNA*-related cardiomyopathy while circumventing severe side effects of excessive MRTFA activation.

**Graphical Abstract:** 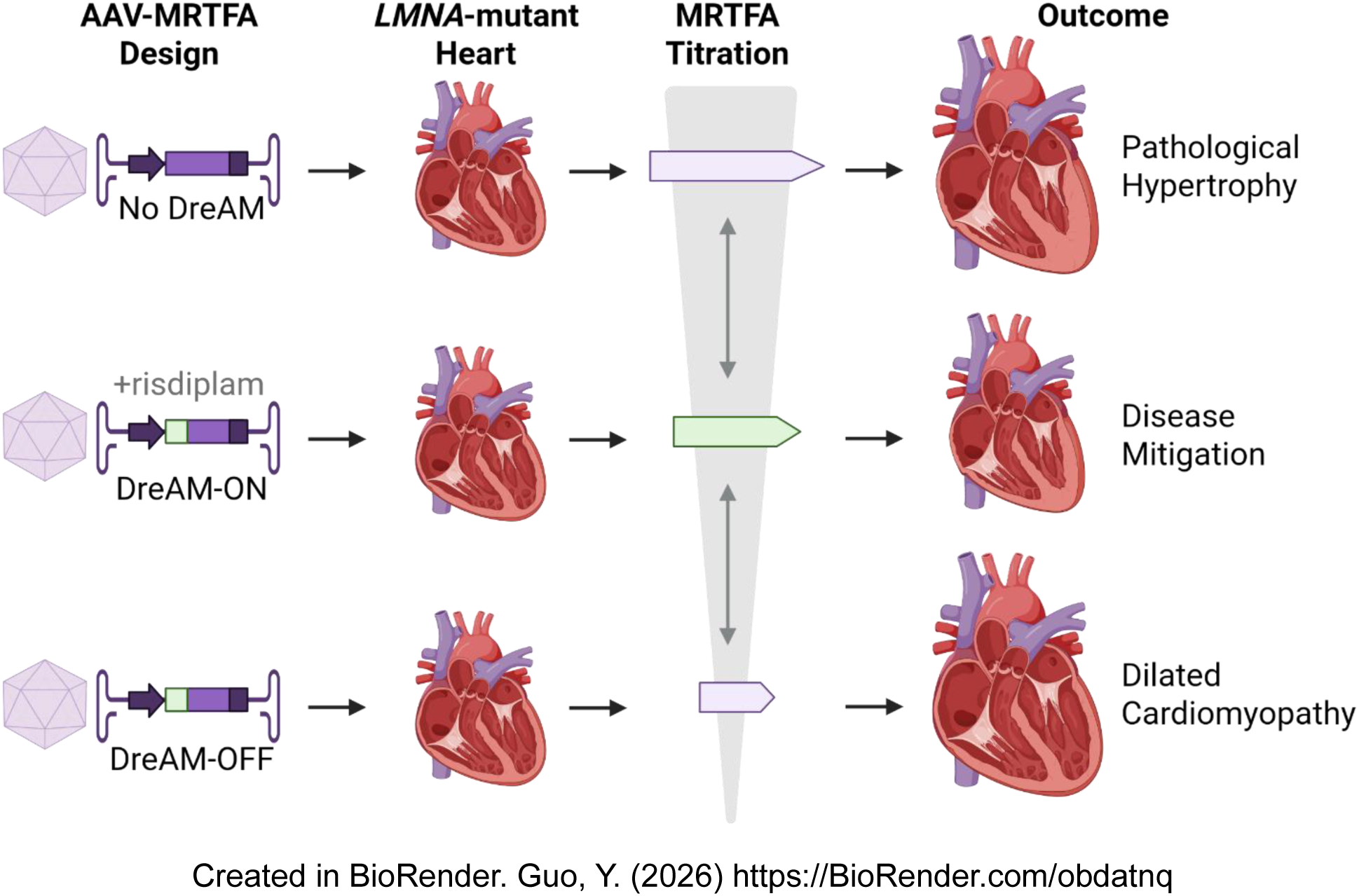

Created in BioRender. Guo, Y. (2026) https://BioRender.com/obdatnq

**Novelty and Significance:** *What is Known?:*

- MRTFA-SRF signaling exhibits strong dosage effects in cardiac development, homeostasis and pathogenesis. Insufficient and excessive MRTFA-SRF signaling leads to dilated cardiomyopathy and pathological hypertrophy, respectively.
- Impaired MRTFA-SRF signaling is known to contribute to *LMNA*-related cardiomyopathy, but AAV-MRTFA therapy is yet to be achieved due to the side effects of uncontrolled AAV-MRTFA expression.
- DreAM is a drug-inducible platform to titrate AAV expression in the heart.

*What New Information Does This Article Contribute?:*

- High-level cardiac MRTFA expression by conventional AAV vectors exhibits severe safety issues due to excessive MRTFA expression, pathological hypertrophy and animal death.
- DreAM could be used to titrate the safe expression levels of AAV-MRTFA to promote cardiomyocyte maturation and ameliorate *LMNA*-related cardiomyopathy.
- *LMNA*-mutant human engineered heart tissues provide a viable platform to assess the efficacy and safety of AAV-DreAM-MRTFA treatment.

## Introduction

The activity of transcriptional regulators is tightly balanced to maintain the normal gene expression networks and physiological functions of the heart. Breakage of this balance due to either insufficient or excessive activity often promotes cardiovascular pathogenesis. Therapeutic intervention in transcriptional regulators is challenging partly due to the difficulty to finely control the dosage effects. Multiple gene therapy studies have reported the necessity to carefully titrate the expression levels of the therapeutic transgene to target an expression window that is both effective and safe. However, such a titratable approach remains rarely implemented in cardiovascular research.

The myocardin-related transcription factors (MRTFs) are representative transcriptional cofactors that exhibit strong dosage effects in the heart. The MRTF family contains myocardin (MYOCD), MRTFA and MRTFB, each of which interacts with the serum response factor (SRF, a cardiac transcription factor) to promote downstream gene expression^1^. The MRTFA-SRF signaling is essential for the proper expression of many genes that are required for structural and functional cardiomyocyte maturation^2–5^. Insufficient MRTFA-SRF activity results in weakened cardiac contractility and dilated cardiomyopathy (DCM)^6–8^. By contrast, excessive MRTFA-SRF signaling is sufficient to promote excessive cardiomyocyte growth and pathological hypertrophy in response to a variety of cardiac insults^9–14^.

Although the pathophysiological functions of MRTFA-SRF signaling have been well established, MRTFA-targeted gene therapy remains challenging due to the difficulty of dosage control particularly in cardiac tropic delivery vectors such as adeno-associated virus (AAV). Recently, an array of tunable RNA switches has been developed to tackle this problem^15–19^. They utilized small-molecule inducers to modify RNA processing to precisely and flexibly adjust AAV transgene expression. Because these technologies are based on RNA but not exogenous proteins, they exhibited low immunogenicity and small sizes that were suitable for AAV delivery. FDA-approved drugs, such as risdiplam, have been repurposed as inducers for these tunable vectors^15–19^, holding the potential of clinical applications.

The drug-elicitable alternative splicing module (DreAM) was one of the RNA switches that were purposely designed for the heart^16^. DreAM is a cassette exon module that harnesses risdiplam to control start codon availability and thereby the expression of the downstream transgene. DreAM is ∼1 kb in length and is compatible with cardiac-specific adeno-associated virus (AAV) vectors. A single dose of risdiplam could induce AAV transgene expression for only 2-3 days. This transient AAV expression was reported to reduce side effects in cardiac regeneration and gene editing in the heart^16,19^. Persistent DreAM activation via daily risdiplam administration was well-tolerated in the heart^16, 20–22^, but whether this platform could be harnessed to titrate the expression levels of transgenes like MRTFA for cardiac gene therapy remains to be explored.

*LMNA* encodes A-type lamins, variants of which account for 5-10% of DCM cases in human^23^. Multiple studies reported impaired cardiomyocyte maturation^24^ accompanied by reduced nuclear MRTFA-SRF signals in *LMNA*-mutant cardiomyocytes^7, 8^. Restoring MRTFA-SRF signaling could potentially promote cardiomyocyte maturation and ameliorate *LMNA*-related cardiac defects. In addition, *LMNA* was implied as a direct downstream gene of SRF^25, 26^. Therefore, MRTFA-SRF activation could potentially compensate for the insufficient *LMNA* expression in *LMNA*-mutant cells. However, conventional AAV-MRTFA supplementation therapy for *LMNA*-related cardiomyopathy has been precluded by the adverse effects of uncontrolled MRTFA activation^9–14^. To solve this problem, this study applied the AAV-DreAM platform to titrate MRTFA expression in the heart and explore a safe and effective expression window for cardiac gene therapy for *LMNA*-related cardiomyopathy.

## Methods

### Data and Material Availability

All materials and data are available upon request to Yuxuan Guo. Sequencing data have been deposited in the NCBI Gene Expression Omnibus (GEO), including single-nucleus RNA-seq (GSE356752) and CUT&RUN (GSE356753). Bulk RNA-seq data have also been submitted to GEO, with the accession number pending assignment. These datasets are currently private and will be made publicly available upon publication. The Major Resources Table is attached to include information and key resources. More information is provided in Supplementary Information.

### Animals

Animal protocols were approved by the Institutional Animal Care and Use Committee of Peking University (Approval No. DLASBF0172) and complied with the Guide for the Care and Use of Laboratory Animals. Animals were housed in a specific pathogen-free (SPF) facility with a 12-hour light/dark cycle and ad libitum access to food and water. Wild-type C57BL/6J mice and Sprague-Dawley rats were obtained from the Department of Laboratory Animal Science, Peking University Health Science Center. Cardiomyocyte-specific *Lmna* conditional knockout (*Myh6-Cre; Lmna^F/F^*, CKO) mice were generated by crossing *Myh6-Cre* transgenic mice (Cyagen Biosciences strain #C001041)^27^ with mice harboring the floxed *Lmna* allele (*Lmna^F/F^*, imported from Yixian Zheng lab at Carnegie Institution with the Jackson Laboratory strain #026284)^28^ on a C57BL/6 background. Cre-negative or floxed-negative littermates served as controls.

### Plasmids

The human *TNNT2* promoter, CMV promoter, DreAM module, and constitutively active MRTFA (caMRTFA) sequences were chemically synthesized or subcloned^3, 16^. To construct the inducible AAV vectors, DreAM was inserted downstream of the TNNT2 or CMV promoter to drive caMRTFA expression. A corresponding positive control (PC) plasmid lacking the DreAM switch (constitutively driving caMRTFA) was generated in parallel. An AAV plasmid harboring an ATG-deleted, non-coding gene cassette was used as the negative control (NC). To assess SRF-dependent transcriptional activation, an SRF-responsive luciferase reporter plasmid driven by CArG-box promoter elements was used (YP37505, Wuyuanbio, Tianjin, China). Key sequence elements are provided in Supplementary Table 1.

### AAV Production

Recombinant AAV vectors (AAV6 and AAV9) were packaged, purified, and titered by OBiO Technology (Shanghai, China) or PackGene Biotech (Guangzhou, China). Briefly, AAV vectors were produced in HEK293T cells via triple-plasmid transfection, purified by iodixanol gradient ultracentrifugation, and titered by quantitative real-time PCR targeting vector genomes.

### Cell culture

HEK293T cells were cultured in high-glucose DMEM supplemented with 10% FBS and 1% penicillin-streptomycin. Neonatal rat ventricular myocytes (NRVMs) were isolated from P0-P2 Sprague-Dawley rats by enzymatic digestion with 0.1% trypsin and 0.056% collagenase, followed by differential pre-plating to enrich cardiomyocytes. Unattached cardiomyocytes were plated in DMEM containing 10% FBS and 0.1 mM BrdU to reduce non-myocyte proliferation. Human embryonic stem cells (H7, WA07, NIH hESC Registry ID: 0061) were maintained under feeder-free conditions and differentiated into functional cardiomyocytes (hESC-CMs) via a commercially available kit (Cellapy, CA2004500, China) using a small-molecule Wnt modulation protocol^29^. Spontaneously beating hESC-CMs were harvested at day 30 for viral transduction and tissue engineering.

### Engineered heart tissue

EHTs were generated as described by Bai et al^30^. Each pair contained 1.2 × 10⁶ neonatal rat cardiac cells or hESC-derived cardiac cells in 80 µL of casting mixture containing 2 mg/mL fibrinogen, 10% (v/v) Matrigel, and 1 U/mL thrombin. The mixture was dispensed into Pluronic F-127-coated PDMS molds containing nylon frames at 40 µL per tissue and incubated at 37°C for 30 min. EHTs were maintained under static conditions for 24 h and subsequently cultured on a shaker. RPMI 1640 was supplemented with 0.1 mM non-essential amino acids, 0.4 mg/mL L-ascorbic acid, and 2 mg/mL 6-aminocaproic acid. Y-27632 (10 µM) and BrdU (100 µM) were added on the day of casting. Medium was replaced every other day. Contractile force and passive tension were measured in DMEM at 37°C using a custom-built system with electrical stimulation and controlled stretching. Force signals were recorded using LabScribe and analyzed using custom scripts in MATLAB R2021b (MathWorks, Natick, MA, USA).

### Statistical Analysis

Statistical analysis was performed using GraphPad Prism 10.1.2. Data normality and variance homogeneity were assessed via Shapiro-Wilk and Brown-Forsythe tests, respectively. Two-group comparisons were analyzed using unpaired two-tailed Student’s t-test (normal, equal variances) or Mann-Whitney U test (non-normal). Multiple-group comparisons were evaluated using ordinary one-way ANOVA with Tukey’s multiple comparisons test (normal, equal variances), Brown-Forsythe and Welch’s ANOVA with Dunnett’s T3 multiple comparisons (normal, unequal variances), or Kruskal-Wallis with Dunn’s multiple comparisons test (non-normal). When all groups were compared with a single control group, ordinary one-way ANOVA with Dunnett’s multiple comparisons test was used instead of Tukey’s test. Data with two independent factors were analyzed using two-way ANOVA with Šídák’s multiple comparisons test, or with Dunnett’s multiple comparisons test when compared with a control group. Survival curves were compared using the log-rank (Mantel-Cox) test. Data are presented as mean ± SD. Statistical significance was defined as ns, not significant; \**P* < 0.05, \*\**P* < 0.01, \*\*\**P* < 0.001, and \*\*\*\**P* < 0.0001.

## Results

### DreAM could titrate MRTFA-SRF signaling in cardiomyocytes

MRTFA senses actin dynamics via its N-terminal RPEL domains. Actin depolymerization releases monomeric actin that interacts with the RPEL domains, excludes MRTFA from the nucleus and inhibits its activity^31^. The deletion of RPEL domains generates the constitutively active MRTFA (caMRTFA) that is often utilized to modulate transcription independent of the actin dynamics states (Fig. 1A)^32^. DreAM is a DNA fragment that is composed of three exons that are separated by two introns. The junction between the second exon and the second intron harbors a unique risdiplam-responsive motif^33–35^ that requires risdiplam to locally stabilize the spliceosome-pre-mRNA complex^36, 37^. Therefore, the second exon is called a pseudoexon, which normally acts as an intron but is spliced into mRNA upon risdiplam treatment^16, 19^. Based on this mechanism, the start codon for caMRTFA is positioned in the pseudoexon to control gene expression in a risdiplam-dependent manner (Fig. 1B).

**Figure 1.**
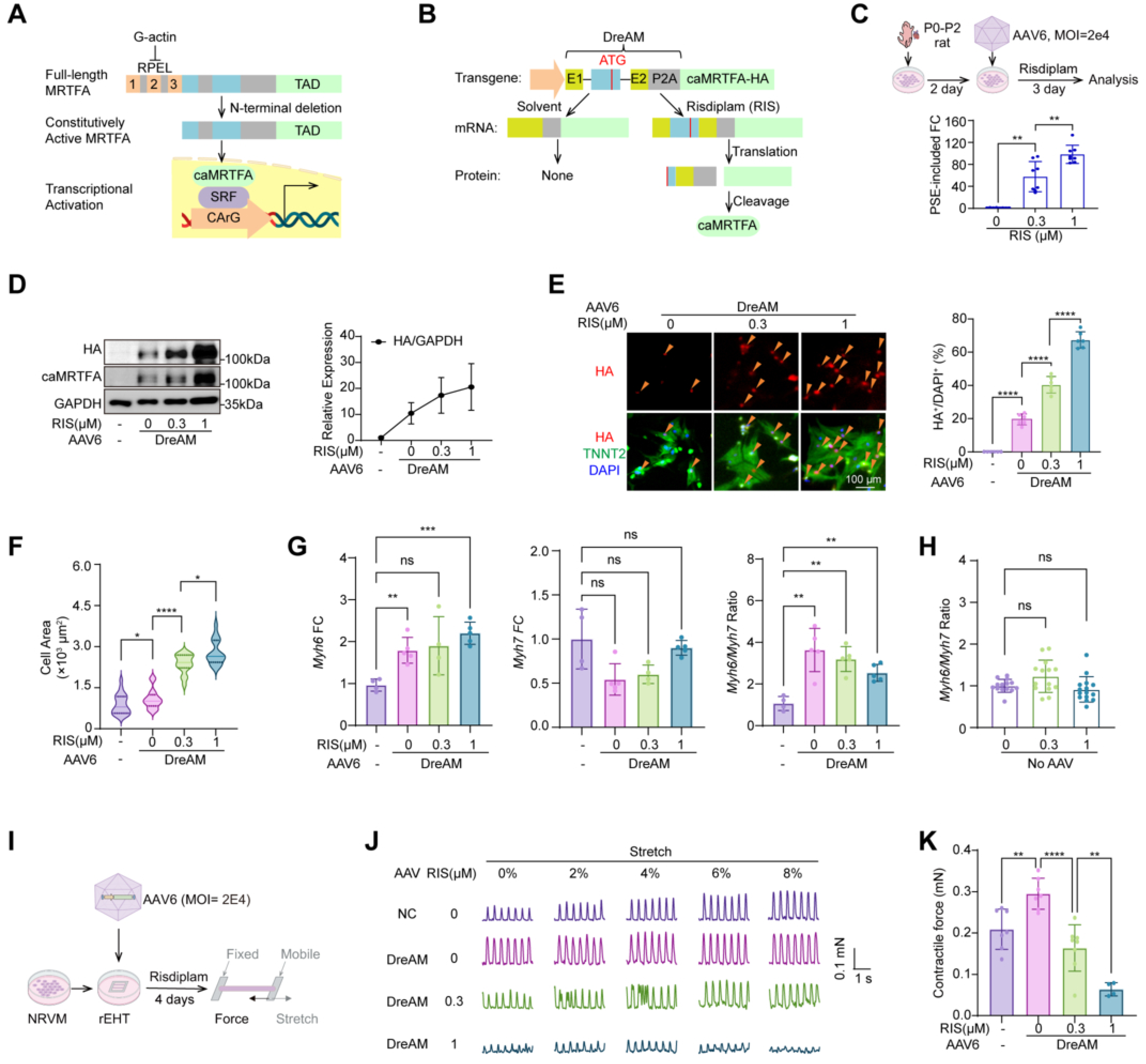
DreAM enables risdiplam-inducible titration of caMRTFA to modulate cardiomyocyte maturation and contractility. (A) Schematic of constitutively active MRTFA (caMRTFA), generated by deleting the N-terminal G-actin-binding RPEL domains. (B) Working mechanism of the drug-elicitable alternative-splicing module (DreAM). Without risdiplam (RIS), the pseudoexon (PSE) is excluded to prevent translational initiation. With risdiplam, pseudoexon inclusion places the ATG (red) in frame with P2A and C-terminally HA-tagged caMRTFA (caMRTFA-HA), and translation followed by cleavage releases intact caMRTFA-HA protein. E1, exon 1. (C) Workflow for AAV6-DreAM-caMRTFA (AAV6-DreAM, MOI = 2E4) analysis in neonatal rat ventricular myocytes (NRVMs) isolated from P0–P2 (postnatal day 0-2) rats (top), and RT-qPCR quantification of PSE-included mRNA in NRVMs treated with 0, 0.3 or 1 μM RIS for 3 days (bottom). N = 7-8 biological replicates. MOI, multiplicity of infection. (D) Western blot of HA and total MRTFA in NRVMs (left) and quantification of HA/GAPDH (right). (E) Immunofluorescence of HA, TNNT2 (cardiac troponin T) and DAPI in NRVMs transduced with AAV6-DreAM (MOI = 2E4) and treated with 0, 0.3 or 1 μM RIS for 3 days (left), and percentage of HA-positive cells among DAPI-positive cells (HA⁺/DAPI⁺, right). Arrowheads, HA-positive nuclei. Scale bar, 100 μm. N = 6 biological replicates. (F) Quantification of cell surface area. N ≥ 15 cells from 3 biological replicates. (G) RT-qPCR quantification of *Myh6* mRNA (left), *Myh7* mRNA (middle), and the *Myh6/Myh7* ratio (right) in NRVMs. N = 4-8 biological replicates. (H) RT-qPCR analysis of the *Myh6/Myh7* ratio in NRVMs treated with RIS alone (No AAV). N > 5 biological replicates. (I) Workflow for rat engineered heart tissue (rEHT) generation from NRVMs transduced with AAV6-DreAM (MOI = 2E4), RIS treatment for 4 days and endpoint force measurement under stretch. (J) Representative contraction traces of rEHTs under 0–8% stretch at the indicated RIS concentrations. (K) Quantification of contractile force of rEHTs at 8% stretch. N = 4-8 rEHTs. Statistical tests: (C, E, F, G, H and K) Brown-Forsythe and Welch ANOVA with Dunnett’s T3 multiple comparisons test. Data are presented as mean ± SD; violin plots show median and interquartile range. ns, not significant; \**P* < 0.05; \*\**P* < 0.01; \*\*\**P* < 0.001; \*\*\*\**P* < 0.0001.

A CMV-DreAM-caMRTFA cassette was constructed in plasmids and transfected into HEK293T cells. After risdiplam treatment for 24 h, reverse-transcription PCR (RT-PCR) and quantitative real-time PCR (RT-qPCR) were performed to confirm dose-dependent inclusion of the pseudoexon during pre-mRNA splicing (Fig. S1A-B). Western blot validated risdiplam-induced caMRTFA protein expression (Fig. S1C). Via a luciferase reporter assay driven by an SRF-dependent promoter carrying the CArG motif^32^, the transcriptional activity of DreAM-regulated MRTFA-SRF signaling was observed (Fig. S1D). Notably, in the absence of risdiplam, DreAM-caMRTFA exhibited a basal activity as expected (Fig. S1D)^19^. Next, the cardiac-specific *TNNT2* promoter was applied to drive DreAM-caMRTFA expression in AAV6, an ideal serotype for in vitro cardiomyocyte transduction (Fig. 1C). Neonatal rat ventricular cardiomyocytes (NRVMs) that received this AAV vector demonstrated dose-dependent pseudoexon inclusion and inducible caMRTFA expression (Fig. 1C-D). These data demonstrate the successful construction of an AAV vector with titratable MRTFA activity in cardiomyocytes.

### Basal MRTFA activation promotes better cardiomyocyte maturation than excessive expression

The MRTF-SRF signaling is key for cardiomyocyte maturation^3–5^. To titrate this activity via DreAM, AAV-treated NRVMs were cultured with 0, 0.3 or 1 μM risdiplam for 3 days before analysis (Fig. 1C). Immunofluorescence confirmed basal caMRTFA expression, which was further enhanced by risdiplam in a dose-dependent manner (Fig. 1E). Cell area analysis uncovered the increase of cardiomyocyte size that is positively correlated with caMRTFA expression (Fig. 1F). No cardiomyocyte hypertrophy was detected when NRVMs were treated with control AAV (Fig. S2A) or risdiplam alone (Fig. S2B). The transcriptional isoform switch from *Myh7* to *Myh6* is a hallmark of cardiomyocyte maturation in rodents^2^, which is reversed when cardiomyocytes undergo pathological hypertrophy^38^. When NRVMs received the basal caMRTFA activity, the *Myh6/Myh7* ratio significantly increased. However, excessive caMRTFA activity via DreAM induction reduced this ratio (Fig. 1G). Similar results were obtained for *Tnni3/Tnni1*, another hallmark of cardiomyocyte maturation (Fig. S2C)^39^. Risdiplam alone did not alter these markers (Fig. 1H and Fig. S2D).

NRVMs were next assembled into engineered heart tissues (EHTs) to assess cardiomyocyte structures and functions in 3D^30, 40, 41^. AAVs were applied to EHTs for 4 days before analysis (Fig. 1I). Immunofluorescence of EHT cryosections confirmed basal and inducible caMRTFA signals (Fig. S3A-S3B). Imaging of α -actinin-2 (ACTN2) revealed improved sarcomere alignment by the basal caMRTFA expression (Fig. S3C). By contrast, further induction of DreAM-caMRTFA perturbed sarcomere assembly (Fig. S3C). Electrically stimulated contractility of EHTs was next measured on a mechanical sensor^30, 40, 41^, which confirmed the enhanced contractile forces by the basal caMRTFA expression (Fig. 1J-K). However, further induction of DreAM-caMRTFA impaired EHT contractility (Fig. 1J-K). Sarcomeric perturbation was not observed when EHTs were treated with risdiplam alone (Fig. S3D).

RNA sequencing was performed to dissect transcriptomic changes upon DreAM-mediated caMRTFA titration in NRVMs. Principal component analysis detected separation between samples treated with negative control (NC) or DreAM-caMRTFA AAVs (Fig. 2A). Further activation of caMRTFA by risdiplam, however, altered transcription toward a different direction. K-means clustering divided the differentially expressed genes into 6 clusters (C1-C6, Fig. 2B and Fig. S4A). Notably, only 29.6% of differentially expressed genes (DEGs in C3-C4) exhibited monotonic correlation with the increase of caMRTFA. By contrast, the expression changes of the other DEGs peaked at the basal AAV-DreAM-caMRTFA level and then remained unaltered (DEGs in C1-C2) or reversed (DEGs in C5-C6) as risdiplam induced additional caMRTFA expression (Fig. 2B and Fig. S4A). Via Gene Ontology (GO) enrichment analysis, representative upregulated genes were involved in classic downstream biological processes of MRTFA-SRF, such as mature sarcomere assembly^5^, oxidative phosphorylation^5^ and nuclear envelope organization^25, 26^ (Fig. 2B and Fig. S4B). By contrast, extracellular matrix, cell motility and mitosis-related GO terms were enriched in downregulated clusters (Fig. 2B and Fig. S4B). Consistently, the *Myh6/Myh7* and *Tnni3/Tnni1* ratios were higher in all DreAM-treated groups than in NC (Fig. 2C). Public transcriptome data of neonatal and adult ventricular cardiomyocytes in rats were analyzed to build a custom gene set of cardiomyocyte maturation (Fig. S4C-F). Gene Set Enrichment Analysis (GSEA) with this gene set confirmed a global increase of cardiomyocyte maturity by the AAV-DreAM-caMRTFA treatment (Fig. 2D).

**Figure 2.**
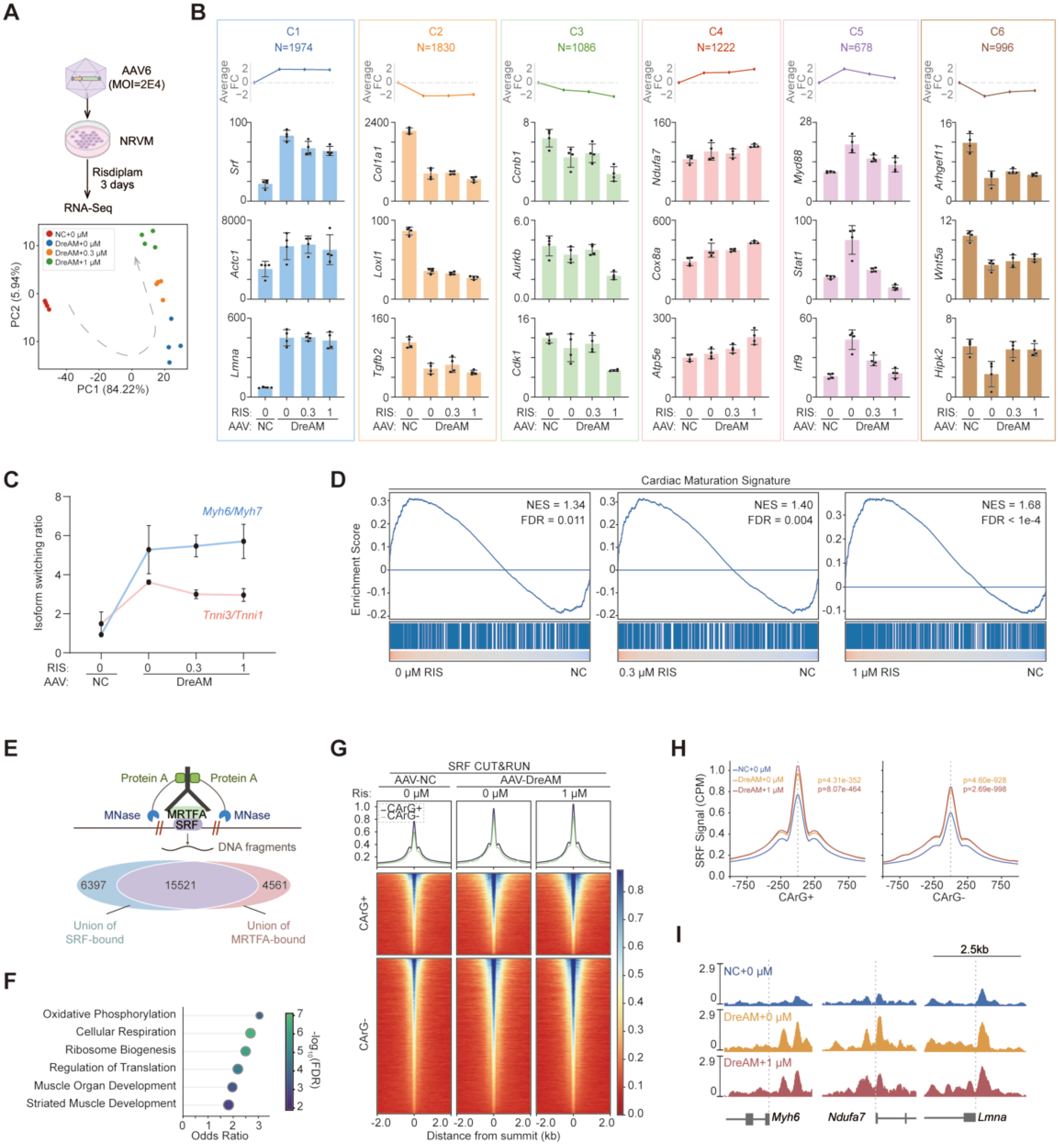
DreAM-tuned caMRTFA expression drives transcriptomic remodeling in NRVMs. (A) Workflow for RNA-seq of NRVMs transduced with AAV6-DreAM (MOI = 2E4) and treated with RIS for 3 days (top), and PCA of RNA-seq samples (bottom). N = 4 biological replicates per group. (B) Mean expression trend of six differentially expressed gene modules (C1–C6) across RIS concentrations (top) and expression (FPKM) of representative genes from C1–C6 (bottom). N, number of genes. (C) Isoform switching ratios of *Myh6/Myh7* and *Tnni3/Tnni1*. (D) GSEA of the cardiac maturation signature in DreAM-transduced NRVMs treated with 0, 0.3 or 1 μM RIS versus NC. FDR, false discovery rate; GO, Gene Ontology; GSEA, gene set enrichment analysis; NES, normalized enrichment score; PCA, principal component analysis. (E) CUT&RUN workflow (top) and Venn diagram of the union of SRF- and MRTFA-bound regions (bottom). (F) GO enrichment of upregulated genes with SRF–MRTFA co-bound promoters. (G) Average profiles and heatmaps of SRF CUT&RUN signals at CArG⁺ and CArG⁻ peaks (±2 kb from summits) in NRVMs transduced with AAV-NC or AAV-DreAM and treated with 0 or 1 μM RIS. (H) Aggregate SRF signal at CArG⁺ (left) and CArG⁻ (right) sites (±750 bp; two-sided locus-paired Wilcoxon signed-rank test with Holm correction on ±250 bp summit windows). (I) SRF CUT&RUN tracks at *Myh6, Ndufa7* and *Lmna.* Dashed lines, transcription start sites (TSSs). Scale bar, 2.5 kb. CPM, counts per million; CUT&RUN, cleavage under targets and release using nuclease.

CUT&RUN^42^ was conducted to profile the occupancy of SRF and MRTFA on chromatin. Two biological replicates were analyzed to acquire high-confidence regions in NRVMs that were treated with variable AAV and risdiplam (Fig. S5A). The majority of SRF (71.1%)- or MRTFA (58%)-bound regions were also unaltered after AAV-DreAM-MRTFA and risdiplam treatment (Fig. S5B). A total of 70.8% of SRF-bound regions overlapped with MRTFA-bound regions (Fig. 2E), which were significantly enriched in promoter regions (Fig. S5C-D) and the CArG motif (Fig. S5E) as expected^26^. Integrative analysis of RNA-seq data with SRF/MRTFA-bound genes uncovered an association between SRF/MRTFA-occupancy and transcriptional up-regulation (Fig. S5F-G). These upregulated co-bound genes were enriched in oxidative phosphorylation and muscle development (Fig. 2F). Although the number of SRF/MRTFA-bound regions did not increase upon DreAM-mediated caMRTFA expression, the intensity of SRF signals was significantly enhanced at both CArG-positive and CArG-negative regions (Fig. 2G-H). Representative examples included SRF-binding to the promoters of *Myh6*, *Ndufa7* and *Lmna*, which were classic downstream targets involved in sarcomere maturation, oxidative phosphorylation and nuclear lamina organization, respectively (Fig. 2I). It is critical to note that the basal AAV-DreAM-caMRTFA expression was sufficient to trigger the enhanced SRF activity. Risdiplam-induced excessive caMRTFA did not add more benefit.

### DreAM circumvents severe adverse effects of the conventional AAV-MRTFA vector in wild-type mice

Excessive MRTFA-SRF activation is known to cause pathological cardiac remodeling^12, 13^, which is a major safety concern that precluded this signal as a therapeutic target for heart diseases^43^. The following studies were next conducted to determine if DreAM could solve this problem. AAV-DreAM-caMRTFA and conventional AAV-caMRTFA (positive control, PC) vectors were packaged into AAV9 and delivered to the heart of adult wild-type mice. Then, solvent or risdiplam was applied to the mice daily to determine cardiac phenotypes (Fig. 3A). In contrast to cardiomyocyte culture in vitro, AAV-DreAM exhibited minimal basal expression in murine hearts (Fig. 3B-C). RT-qPCR and western blot confirmed risdiplam-induced, dose-dependent, caMRTFA expression that was significantly lower than the conventional PC group (Fig. 3B-C). PC-treated animals died between 2 and 4 weeks after AAV injection (Fig. 3D). Echocardiogram uncovered evident increase of left ventricular wall thickness and moderate decrease of ejection fraction (Fig. 3E-F). Doppler ultrasound confirmed impaired diastolic function in PC-treated animals (Fig. 3G-H). By contrast, these phenotypes were prevented in the AAV-DreAM-treated groups (Fig. 3D-H). The hearts were extracted for histological analysis, which further confirmed pathological cardiomyocyte enlargement and increased matrix deposition in the myocardium of PC-treated hearts (Fig. 3I-K). By contrast, no such phenotypes were observed in hearts treated with AAV-DreAM-caMRTFA alone. Although risdiplam-induced caMRTFA expression triggered dose-dependent increase of cardiomyocyte cross-sectional area and fibrosis area (Fig. 3I-K), the severity of these phenotypes was significantly lower than the conventional vector. RT-qPCR analysis of *Nppa* and *Nppb* further justified the ability of DreAM to circumvent the severe adverse effects of the conventional AAV-caMRTFA vector in the heart (Fig. 3L-M).

**Figure 3.**
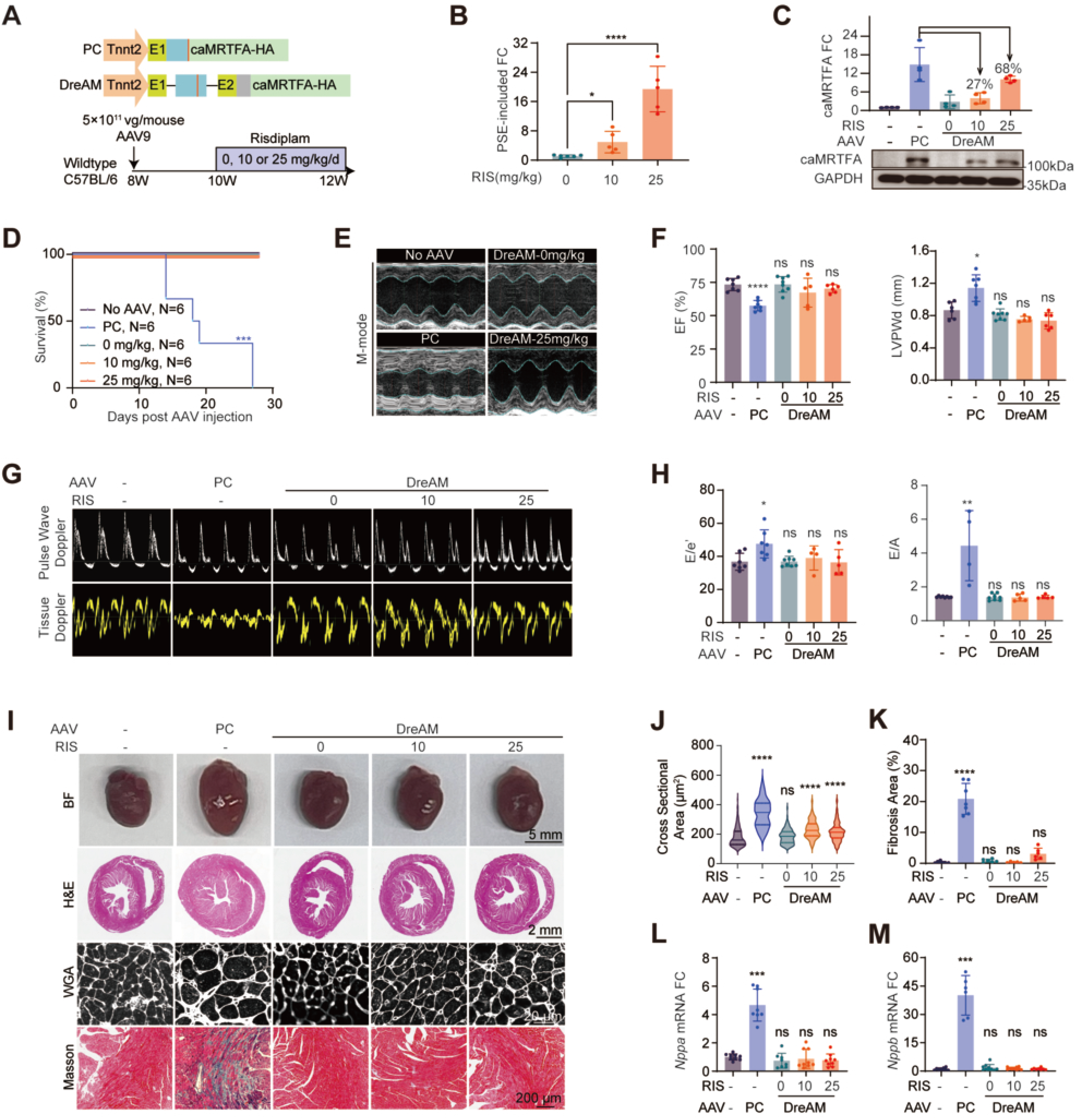
DreAM prevents cardiac toxicity caused by constitutive caMRTFA expression in mice. (A) Schematic of AAV9-PC or AAV9-DreAM (5 × 10^11^ vg per mouse, i.v.) injection at 8 weeks and daily RIS (0, 10 or 25 mg/kg/d, p.o.) gavage from 10 to 12 weeks in C57BL/6 mice. i.v., intravenous; p.o., oral. (B) RT-qPCR quantification of PSE-included mRNA in hearts. N = 5 mice. (C) Western blot of caMRTFA in hearts (top, quantification; bottom, blot). Percentages, caMRTFA level relative to PC. N = 3 mice. (D) Survival curves of mice after AAV injection. N = 6 mice per group. (E) Representative M-mode echocardiograms. (F) Quantification of EF and LVPWd. N = 5-8 mice. (G) Representative pulsed-wave Doppler and tissue Doppler images. (H) Quantification of E/e′ and E/A. N = 4-8 mice. (I) Representative images of whole hearts (BF) and heart sections stained with H&E, WGA and Masson’s trichrome. (J) Quantification of cardiomyocyte cross-sectional area by WGA staining. N ≥ 120 cells from 3 mice. (K) Quantification of fibrotic area by Masson’s trichrome staining. N = 5-7 mice. (L, M) RT-qPCR quantification of *Nppa* (L) and *Nppb* (M) mRNA. N = 6-10 mice. BF, bright field; E/A, ratio of early to late mitral inflow velocity; E/e′, ratio of early mitral inflow velocity to early mitral annular velocity; EF, ejection fraction; H&E, hematoxylin and eosin; LVPWd, left ventricular posterior wall thickness at end-diastole; PC, positive control (constitutive caMRTFA expression); WGA, wheat germ agglutinin. Statistical tests: (B, C, F, H, K, L and M) Brown-Forsythe and Welch ANOVA with Dunnett’s T3 multiple comparisons test, (D) log-rank (Mantel-Cox) test, and (J) Kruskal-Wallis test with Dunn’s multiple comparisons test. Data are mean ± SD. ns, not significant; \**P* < 0.05; \*\**P* < 0.01; \*\*\**P* < 0.001; \*\*\*\**P* < 0.0001.

### DreAM-titrated AAV-MRTFA ameliorates cardiomyopathy with *LMNA* deficiency

*LMNA*, a direct target of MRTFA-SRF signaling, is a major cause of inherited cardiomyopathy^23^. Reduced MRTFA activity was considered a key mechanism underlying cardiomyopathy with *LMNA* deficiency^7, 8^. Therefore, after verifying MRTFA reduction (Fig. 4A) in the heart of the *Myh6-Cre; Lmna^F/F^* (CKO) mice, a widely used preclinical model of *LMNA*-related cardiomyopathy^44^, this study examined the potential benefit of AAV-DreAM-caMRTFA treatment on this disease. 10 mg/kg/day or lower doses of risdiplam were reported to be safe in mice^20–22^, thus 0, 2 or 10 mg/kg/day risdiplam was applied to the CKO mice that received 2 × 10¹¹ vg AAV-DreAM-caMRTFA treatment at postnatal day 1 (Fig. 4B). At two weeks after daily risdiplam treatment, western blot and immunofluorescence verified risdiplam-induced, dose-dependent, caMRTFA expression in the CKO hearts (Fig. 4C-D). Echocardiogram showed severely impaired systolic function in the CKO mice, which was unaltered when the mice received the AAV-DreAM vector (Fig. 4E-F). However, risdiplam-induced caMRTFA upregulation significantly improved cardiac contractility in a dose-dependent manner (Fig. 4E-F). Histological analysis of the heart demonstrated restored cardiomyocyte size toward wild-type levels and reduced interstitial fibrosis (Fig. 4G-I).

**Figure 4.**
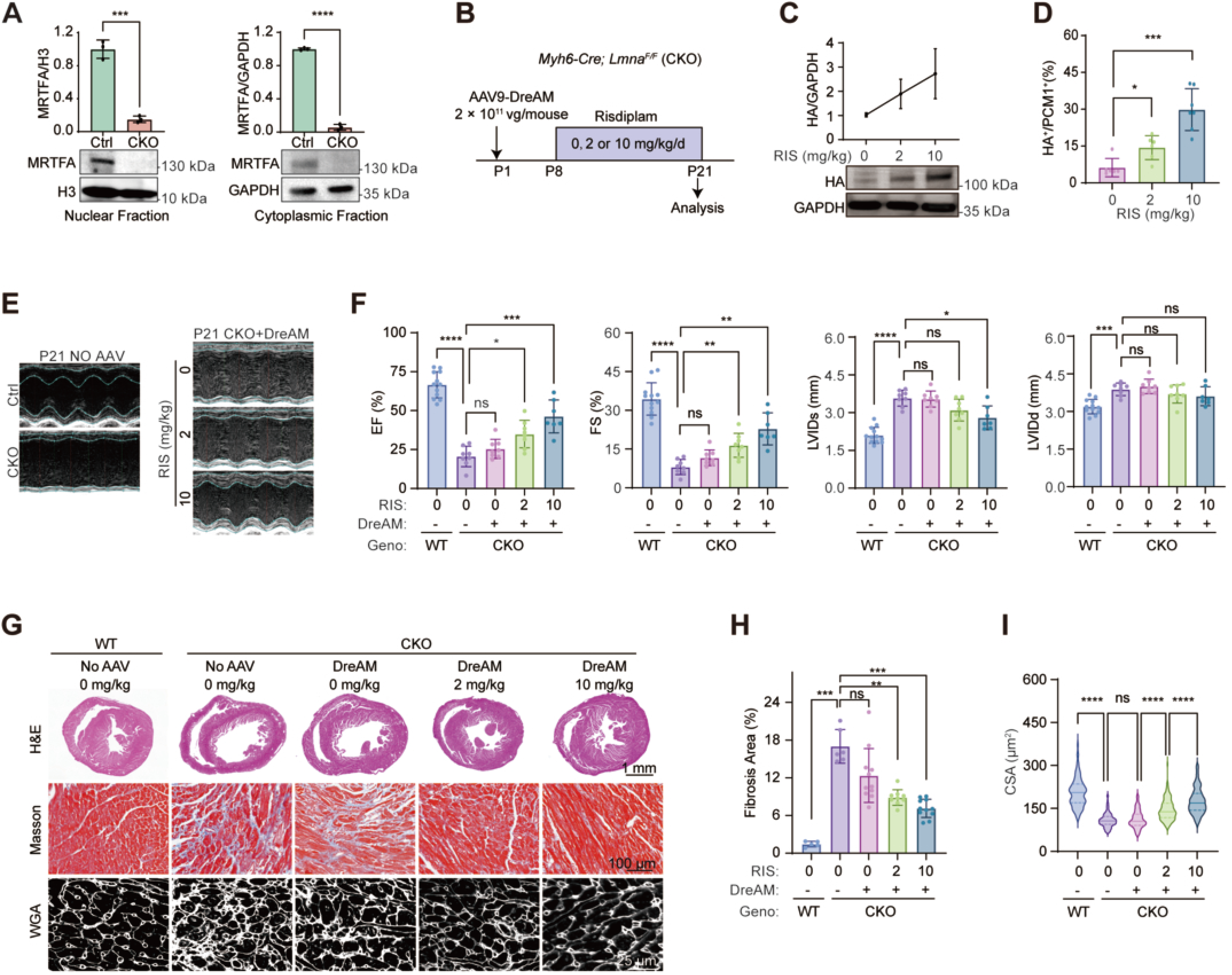
DreAM-controlled caMRTFA expression ameliorates cardiomyopathy in *Lmna*-deficient mice. (A) Western blot analysis and quantification of MRTFA protein levels in cardiac nuclear (left; Histone H3 as nuclear loading control) and cytoplasmic (right; GAPDH as cytoplasmic loading control) fractions from control (Ctrl) and *Myh6-Cre; Lmna^F/F^* (CKO) mice at P21. N = 3 mice. (B) Schematic of AAV9-DreAM (2 × 10¹¹ vg/mouse, s.c.) injection at P1 and daily RIS (0, 2 or 10 mg/kg/d, s.c.) injection from P8 to P21 in CKO mice. s.c., subcutaneous. (C) Representative Western blot and quantification of HA-tagged caMRTFA relative to GAPDH. N = 6 mice. (D) Percentage of HA⁺ nuclei among PCM1⁺ cardiomyocytes (HA⁺/PCM1⁺). N = 6-7 mice. (E) Representative M-mode echocardiograms at P21. (F) Quantification of EF, FS, LVIDs and LVIDd. N = 7-8 mice. (G) Representative images of heart sections stained with H&E, Masson’s trichrome and WGA. (H) Quantification of fibrotic area by Masson’s trichrome staining. N = 5-11 mice. (I) Quantification of cardiomyocyte cross-sectional area (CSA) by WGA staining; violin plots show median and interquartile range. N ≥ 120 cells from 3 mice. EF, ejection fraction; FS, fractional shortening; H&E, hematoxylin and eosin; LVIDd/s, left ventricular internal diameter at end-diastole/systole. Statistical tests: (A) unpaired two-tailed Student’s t-test, (D, F, and H) Brown-Forsythe and Welch ANOVA with Dunnett’s T3 multiple comparisons test, and (I) Kruskal-Wallis test with Dunn’s multiple comparisons test. Data are mean ± SD. ns, not significant; \**P* < 0.05; \*\**P* < 0.01; \*\*\**P* < 0.001; \*\*\*\**P* < 0.0001.

Single-nucleus RNA sequencing of wild-type, CKO and AAV-DreAM-treated hearts was performed to characterize the molecular mechanisms of AAV-DreAM-caMRTFA treatment (Fig. 5A). Clusters of cardiomyocyte nuclei were distinguished from non-myocytes via cardiomyocyte-specific markers (Fig. S6A). AAV transcripts were specifically detected in cardiomyocyte clusters, validating cardiomyocyte-specific gene delivery (Fig. S6B). Ventricular cardiomyocyte nuclei were subsequently clustered into 6 clusters (vCM1-6), among which vCM1, vCM2/3/5/6 and vCM4 represented wild-type, CKO and caMRTFA-treated cardiomyocytes, respectively (Fig. 5B-C). Notably, AAV transcripts were detected in comparable proportions of AAV-DreAM-treated cardiomyocytes regardless of solvent or risdiplam treatment because DreAM works via a post-transcriptional mechanism (Fig. 5D)^16, 19^. The expression of mature cardiomyocyte markers was integrated to assign a maturity score to each nucleus, which revealed reduced maturity of the CKO cardiomyocytes as expected^24^ (Fig. 5E). DreAM-mediated caMRTFA activation partially restored the expression of mature markers that are key for sarcomere contraction (*Myh6, Tnni3*), calcium handling (*Atp2a2, Ryr2*) and mitochondrial metabolism (*Cpt1b*) (Fig. 5F). Differential expression analysis discovered rescued expression of over 2500 genes upon DreAM-mediated caMRTFA activation (Fig. 5G). Overlay analysis with published SRF BioChIP-seq data^45^ in murine hearts implied that more than half of the caMRTFA-reactivated genes were direct downstream targets of SRF (Fig. 5H). They were mainly enriched in muscle contraction, glucolipid metabolism and energy production (Fig. 5I).

**Figure 5.**
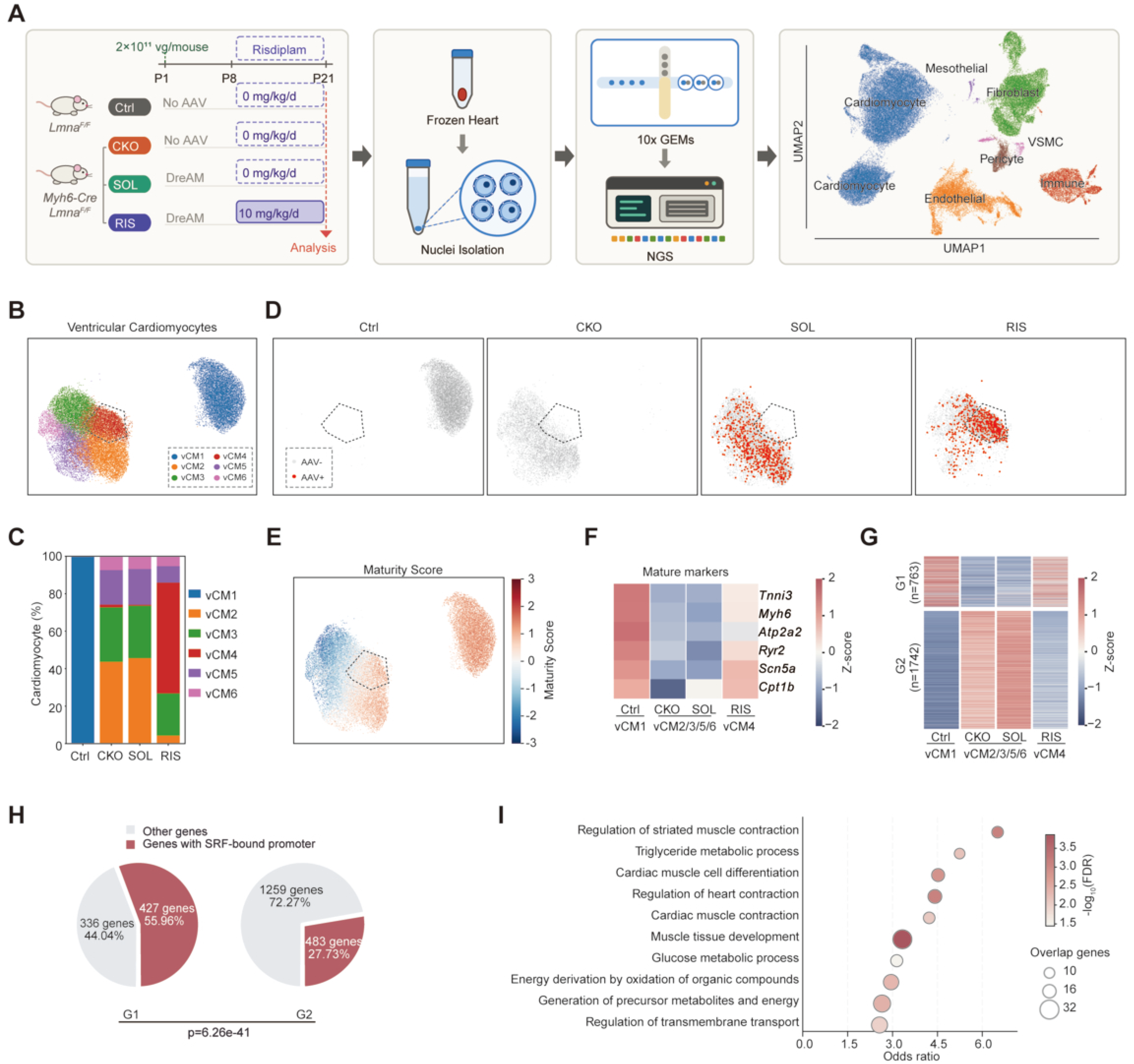
The snRNA-seq analysis reveals that DreAM-MRTFA promotes cardiomyocyte maturation in *Lmna*-deficient hearts. (A) Workflow for snRNA-seq of hearts at P21 from Ctrl, CKO, SOL and RIS mice (AAV9-DreAM, 2×10¹¹ vg/mouse, injected at P1; RIS from P8 to P21), and UMAP of all nuclei annotated by cell type. (B) UMAP of ventricular cardiomyocytes, clustered into vCM1–vCM6. Dashed outline, vCM4. (C) Proportion of vCM1–vCM6 in each group. (D) UMAP of ventricular cardiomyocytes by group. AAV⁺ nuclei are in red. (E) Maturity score of ventricular cardiomyocytes. (F) Heatmap of mature marker genes in vCM1 (Ctrl), vCM2/3/5/6 (CKO and SOL) and vCM4 (RIS). (G) Heatmap of rescued gene sets G1 (downregulated in CKO and upregulated by RIS; n = 763) and G2 (upregulated in CKO and downregulated by RIS; n = 1742) across the indicated populations. (H) Proportion of G1 and G2 genes with SRF-bound promoters. (I) GO-BP enrichment of G1 genes with SRF-bound promoters. snRNA-seq, single-nucleus RNA sequencing; UMAP, uniform manifold approximation and projection; vCM, ventricular cardiomyocyte cluster.

To further determine the effect of DreAM-caMRTFA in a human-related model, H7 human embryonic stem cells (hESCs) were edited to harbor a heterozygous *LMNA* frameshift mutation denoted as *LMNA^K542fs/+^* (Fig. S7A and S7C). Similar to other *LMNA* truncating variants, *LMNA^K542fs/+^* resulted in reduced Lamin-A/C expression and served as a haploinsufficient model^46^ (Fig. 6A and S7B). Defects in nuclear shape and sarcomere organization were confirmed (Fig. S7D). Reduced MRTFA and SRF expression and impaired contractility were validated in *LMNA^K542fs/+^* hESC-derived EHTs (Fig. 6A-D). AAV6-DreAM-caMRTFA was applied to the mutant EHTs and basal caMRTFA expression was detectable similar to the previous NRVM data. Risdiplam further enhanced caMRTFA expression in a dose-dependent manner (Fig. 6E-I). Interestingly, as direct downstream targets of MRTFA-SRF signaling, SRF and Lamin-A/C levels were partly restored by caMRTFA treatment (Fig. 6F-G). Nuclear shapes were also recovered in proportion to Lamin-A/C (Fig. 6J). However, sarcomere organization, isoform switching and EHT contractility were rescued only at basal caMRTFA levels while excessive DreAM-caMRTFA activation impaired EHT maturation and function (Fig. 6H-M). These data demonstrated AAV-DreAM as a valuable tool to titrate the appropriate levels of MRTFA to ameliorate *LMNA*-related cardiomyopathy.

**Figure 6.**
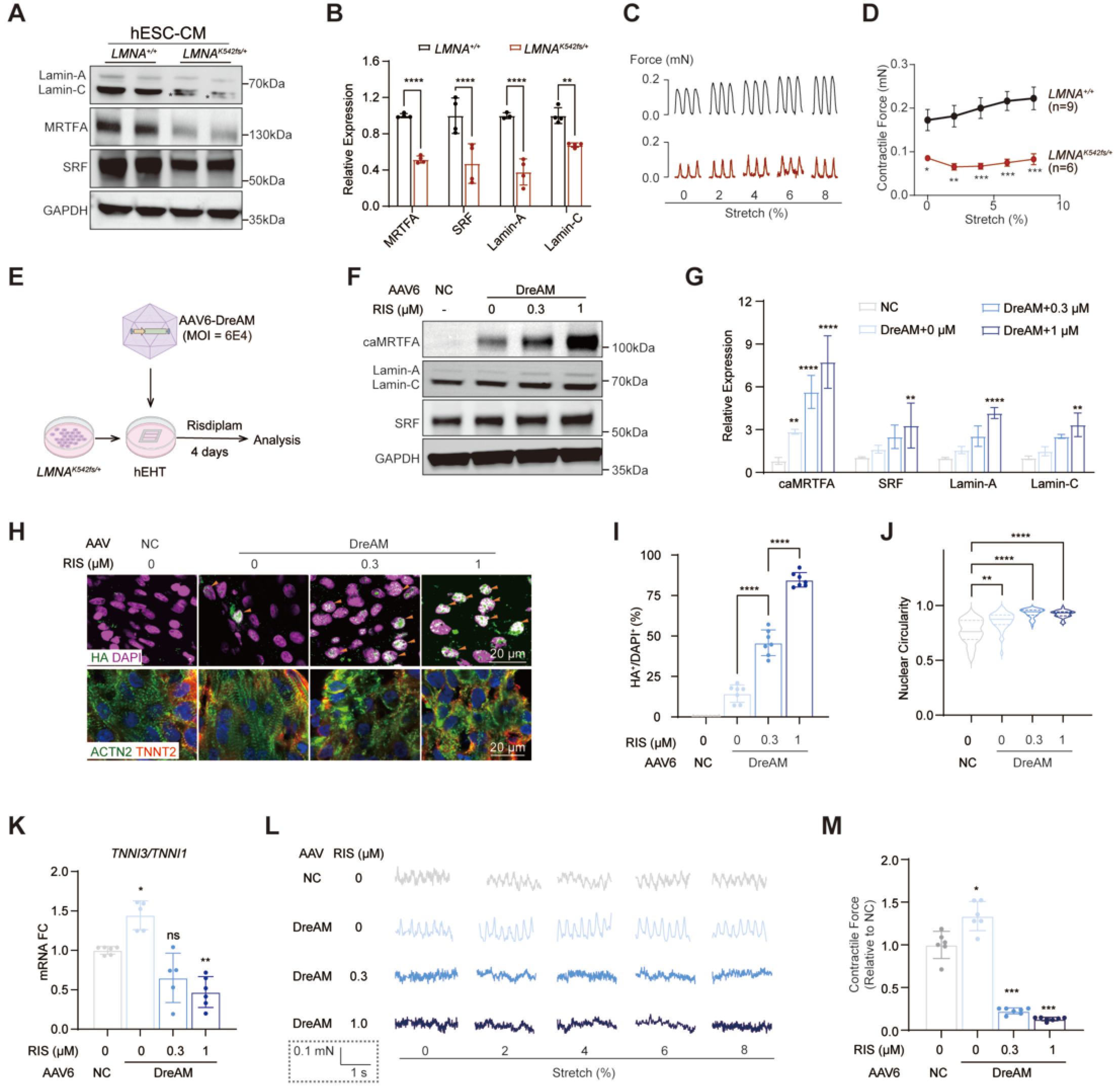
DreAM-tuned caMRTFA expression modulates contractility in *LMNA*-mutant human engineered heart tissues. (A, B) Western blot (A) and quantification (B) of Lamin-A/C, MRTFA and SRF in *LMNA^+/+^* and *LMNA^K542fs/+^* human embryonic stem cell-derived cardiomyocytes (hESC-CMs). Asterisks, truncated Lamin-A/C from the mutant allele. N = 3-4 biological replicates. (C, D) Representative twitch traces (C) and quantification of contractile force (D) of *LMNA^+/+^* and *LMNA^K542fs/+^* human engineered heart tissues (hEHTs) under 0–8% stretch. N = 9 and 6 hEHTs, respectively. (E) Schematic of AAV6-DreAM transduction (MOI = 6E4) and RIS treatment for 4 days in *LMNA^K542fs/+^* hEHTs. (F, G) Western blot (F) and quantification (G) of Lamin-A/C, MRTFA and SRF in hESC-CMs. N = 3 biological replicates. (H) Immunofluorescence of HA (green) and DAPI (magenta) (top), and of ACTN2 (green), TNNT2 (red) and DAPI (blue) (bottom) in hEHTs. Arrowheads, HA⁺ nuclei. Scale bars, 20 μm. (I) Quantification of HA⁺/DAPI⁺ cells. N = 6-7 hEHTs. (J) Quantification of nuclear circularity. N ≥ 32 nuclei from 3 biological replicates. (K) RT-qPCR quantification of *TNNI3/TNNI1* mRNA. N = 5-6 biological replicates. (L) Representative twitch traces of hEHTs under 0–8% stretch. Scale bars, 0.1 mN and 1 s. (M) Quantification of contractile force relative to NC (negative control). N = 6-7 hEHTs. Statistical tests: (B and D) two-way ANOVA with Šídák’s multiple comparisons test, (G) two-way ANOVA with Dunnett’s multiple comparisons test, (I) ordinary one-way ANOVA with Tukey’s multiple comparisons test, (J) Kruskal-Wallis test with Dunn’s multiple comparisons test, and (K and M) Brown-Forsythe and Welch ANOVA with Dunnett’s T3 multiple comparisons test. Data are mean ± SD. ns, not significant; \**P* < 0.05; \*\**P* < 0.01; \*\*\**P* < 0.001; \*\*\*\**P* < 0.0001.

## Discussion

Across the transcriptome, gene expression levels range over 5-6 orders of magnitude ^47^. By contrast, AAV-mediated expression is confined to a narrow window determined by vector dose and promoter strength. AAV gene therapy is hindered by this limited expression that is insufficient to supplement highly abundant genes. On the other hand, AAV expression could be overwhelming for lowly expressed gene targets^48, 49^. This problem could hardly be solved by titrating AAV doses, which adjusts viral transduction rates but not the transcriptional activity of individual vectors. When AAV was titrated down to a single copy per cell, its expression could still be excessive for low-level genes.

The DreAM platform was designed to solve this problem by providing the ability to flexibly adjust AAV expression while maintaining copy numbers unaltered in the heart^16, 19^. Risdiplam induces the expression of AAV-DreAM within a safe dosage range (e.g., <10 mg/kg in mice)^20–22^, thereby serving as a desirable platform to titrate the appropriate levels for the gene of interest. Risdiplam is mechanistically safe because it acts in a sequence-dependent manner, specifically alters splicing of a small number of RNA loci and does not globally change RNA splicing^33–37^.

The pivotal roles of MRTFA-SRF signaling in cardiac pathophysiology have been investigated for more than 20 years, but a therapeutic approach to manipulate MRTFA remains unestablished. RhoA, as the upstream regulator of MRTFA, has been extensively studied as a drug target^43^, but the specificity of these drugs for MRTFA-SRF was limited. Transgenic supplementation often overexpressed MRTFA at an excessive amount that triggered severe adverse effects. Therefore, DreAM-mediated MRTFA titration offered a critical step to identify the correct expression level that is both effective and safe.

*LMNA*-related cardiomyopathy is particularly suitable for MRTFA-targeted gene therapy. Reduced MRTFA-SRF activity and cardiomyocyte maturation defects were reported as an important component of *LMNA*-related cardiomyopathy^7, 8, 24^. *LMNA* is indeed a direct target of MRTFA with the promoter bound with SRF. Therefore, AAV-DreAM-based MRTFA supplementation could exert dual mechanisms, including the recovery of cardiomyocyte maturity and the direct compensation for *LMNA* haploinsufficiency.

*LMNA*-related cardiomyopathy exhibits distinct genotype-phenotype relationship between human and rodents. For instance, cardiomyopathy phenotypes were usually restricted to homozygous mutant mice but detectable in heterozygous mutant human models^23^. MRTFA-based *LMNA* upregulation is validated in human heterozygous models, which is impossible in murine homozygous mutants when both alleles are mutated. These data justified the human pluripotent stem cell models as one critical foundation of future cardiovascular research.

Notably, the AAV-DreAM vectors behaved differently in cell culture versus in mice, due to the distinct cardiomyocyte exposure levels to AAV and risdiplam. In neonatal mice, AAV-DreAM activation was limited to 30-40% cardiomyocytes to ensure that both AAV and risdiplam remained within the safe dose range (Fig. 4D)^16^. This intermediate transduction rate kept the leaky expression of DreAM as well as the MRTFA-driven pathological hypertrophy undetectable. By contrast, in cardiomyocyte and EHT culture systems, cells were freely and persistently exposed to AAV with a high transduction rate over 80% (Fig. S3B and Fig. 6I). At this high copy number, basal expression of AAV-DreAM was sufficient to promote MRTFA-mediated cardiomyocyte maturation and no additional benefit was acquired by further enhancing AAV expression.

Based on the ability to titrate the proper AAV expression level for a given gene, the next step is to build auto-regulatory elements to target that expression level by AAV alone. For instance, diverse cardiac-specific promoters with a wide range of activity should be created for gene expression across multiple orders of magnitude. These new promoters could be coupled with microRNA-based feedback loops^50^ to fine-tune AAV expression to the desired levels.

## Article Information

### Author Contributions

Y.G. conceived the research. Y.G. and D. Zhao supervised the study. Jin Liu is responsible for animal and NRVM studies. Y.Y. is responsible for bioinformatic analysis. J. Li is responsible for stem cell and EHT studies. D.Q., C.G., Z.W., D. Zhang, K.W. and K.X. provided technical assistance in stem cell differentiation and EHT construction. Y.Z. provided technical assistance in DreAM analysis. D. Zhao, W.N. and Jian Liu provided technical assistance in bioinformatic analysis.

## Acknowledgments

We thank Prof Yixian Zheng (Carnegie Institution, USA) for providing the *Lmna^F/F^* mice. We thank PackGene Biotech and OBiO Tech for adeno-associated virus (AAV) production.

## Footnote

Nonstandard Abbreviations and Acronyms AAV, adeno-associated virus

MRTFA, myocardin-related transcription factor

caMRTFA, constitutively active myocardin-related transcription factor DCM, dilated cardiomyopathy

DreAM, drug-elicitable alternative splicing module EHT, engineered heart tissue

NRVM, neonatal rat ventricular cardiomyocyte SRF, serum response factor

RIS, risdiplam ACTN2, α-actinin-2

TNNT2, cardiac troponin T NC, negative control

PSE, pseudoexon

PCM1, pericentriolar material 1

## Major Resources Table

In order to allow validation and replication of experiments, all essential research materials listed in the Methods should be included in the Major Resources Table below. Authors are encouraged to use public repositories for protocols, data, code, and other materials and provide persistent identifiers and/or links to repositories when available. Authors may add or delete rows as needed.

### Mouse Models Used in This Study

| **Strain** | **Vendor or Source** | **Background Strain** | **Sex** | **Other Information (e.g. breeding scheme for F1, F2…if applicable)** | **Persistent ID / URL** |
|---|---|---|---|---|---|
| C57BL/6J (wild-type) | Department of Laboratory Animal Science, Peking University Health Science Center | C57BL/6J | M | Adult wild-type mice used for the AAV-DreAM safety study or as healthy control. | NA |
| *Myh6-Cre* | Cyagen Biosciences | C57BL/6J | M/F | A transgenic mouse line driving cardiomyocyte-specific Cre recombinase. | Strain #C001041 |
| *Lmna<sup>F/F</sup>* | Yixian Zheng lab at Carnegie Institution, also deposited at the Jackson Laboratory | C57BL/6J | M/F | Floxed *Lmna* allele used for conditional knock-out breeding with Myh6-Cre. | Strain #026284 |

### Additional Species Used in This Study (if applicable)

| **Strain** | **Vendor or Source** | **Background Strain** | **Sex** | **Other Information (e.g. breeding scheme for F1, F2…if applicable)** | **Persistent ID / URL** |
|---|---|---|---|---|---|
| Sprague-Dawley rat (neonatal, 1–3 days old) | Department of Laboratory Animal Science, Peking University Health Science Center | Sprague-Dawley | M/F | Ventricles used to isolate Neonatal Rat Ventricular Myocytes (NRVMs) for primary culture. | NA |

### Antibodies

| **Target antigen** | **Vendor or Source** | **Catalog #** | **Working concentration** | **Persistent ID / URL** |
|---|---|---|---|---|
| HA | CST | 3724S | 1:200 (IF) | https://www.cellsignal.cn/products/primary-antibodies/ha-tag-c29f4-rabbit-monoclonal-antibody/3724 |
| HA | AlpVHHs | 003-201-001 | 1:1000 (WB) | https://alpvhhs.cn/Recombinant_Tag_Antibody/Anti_HA_tag_Rabbit_antibody_003-201-001.html |
| TNNT2 | Abcam | ab8295 | 1:200 (IF) | https://www.abcam.cn/products/primary-antibodies/cardiac-troponin-t-antibody-1c11-ab8295 |
| ACTN2 | Proteintech | CL488-85857-4 | 1:200 (IF) | https://www.ptgcn.com/products/ACTN2-Antibody-CL488-85857-4.htm |
| Lamin B1 | Abcam | ab16048 | 1:200 (IF) | https://www.abcam.cn/products/primary-antibodies/lamin-b1-antibody-nuclear-envelope-marker-ab16048 |
| PCM1 | Proteintech | 19856-1-AP | 1:200 (IF) | https://www.ptgcn.com/products/PCM1-Antibody-19856-1-AP.htm |
| PCM1 | Santa Cruz | sc-398365 | 1:20 (IF) | https://www.scbt.com/p/pcm1-antibody-g-6 |
| LMNA | Abcam | ab8980 | 1:1000 (WB) | https://www.abcam.cn/products/primary-antibodies/lamin-a-antibody-133a2-nuclear-envelope-marker-ab8980 |
| SRF | Proteintech | 16821-1-AP | 1:3000 (WB)<br>1:50 (CUT&RUN) | https://www.ptgcn.com/products/SRF-Antibody-16821-1-AP.htm |
| MRTFA | Proteintech | 21166-1-AP | 1:200 (IF); 1:1000 (WB); 1:50 (CUT&RUN) | https://www.ptgcn.com/products/MKL1-Antibody-21166-1-AP.htm |
| Histone H3 | Proteintech | 17168-1-AP | 1:3000 (WB) | https://www.ptgcn.com/products/Histone-H3-Antibody-17168-1-AP.htm |
| GAPDH | Servicebio | ZB15004-HRP-100 | 1:10000 (WB) | https://www.servicebio.cn/goodsdetail?id=21610 |

### DNA/cDNA Clones

| **Clone Name** | **Sequence** | **Source / Repository** | **Persistent ID / URL** |
|---|---|---|---|
| pAAV-Tnnt2-DreAM-caMRTFA-HA | TNNT2 promoter, DreAM module, caMRTFA, HA tag | Built in-house | NA |
| pAAV-Tnnt2-caMRTFA-HA (PC) | TNNT2 promoter, caMRTFA, HA tag (Positive control) | Built in-house | NA |
| pAAV-CMV-DreAM-caMRTFA-HA | CMV promoter, DreAM module, caMRTFA, HA tag | Built in-house | NA |
| pAAV-CMV-caMRTFA-HA (PC) | CMV promoter, caMRTFA, HA tag (Positive control) | Built in-house | NA |
| pGL4-CArG-Luciferase | CArG-box elements driving Firefly Luciferase (SRF reporter) | Built in-house | NA |

### Cultured Cells

| **Name** | **Vendor or Source** | **Sex (F, M, or unknown)** | **Persistent ID / URL** |
|---|---|---|---|
| HEK293T | ATCC, USA | Unknown | Cat# CRL-3216 |
| Neonatal Rat Ventricular Myocytes (NRVMs) | Isolated from Sprague-Dawley rat | Unknown | NA |
| H7 hESCs (WT) | WiCell Research Institute, USA | F | NIH hESC Registry ID: 0061 / WA07 |
| H7 hESCs (*LMNA<sup>K542fs/+</sup>*) | Generated in-house via CRISPR/Cas9 editing from H7 hESCs | F | NA |

### Data & Code Availability

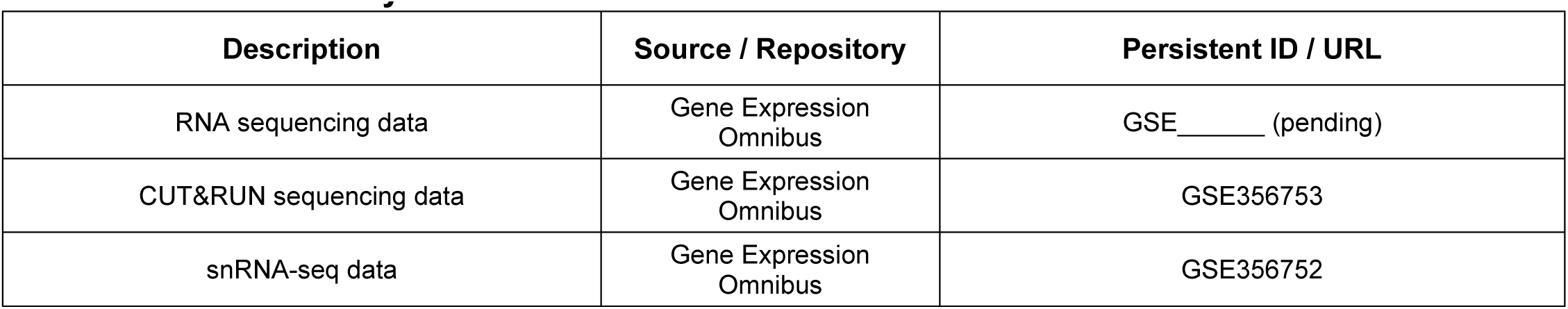
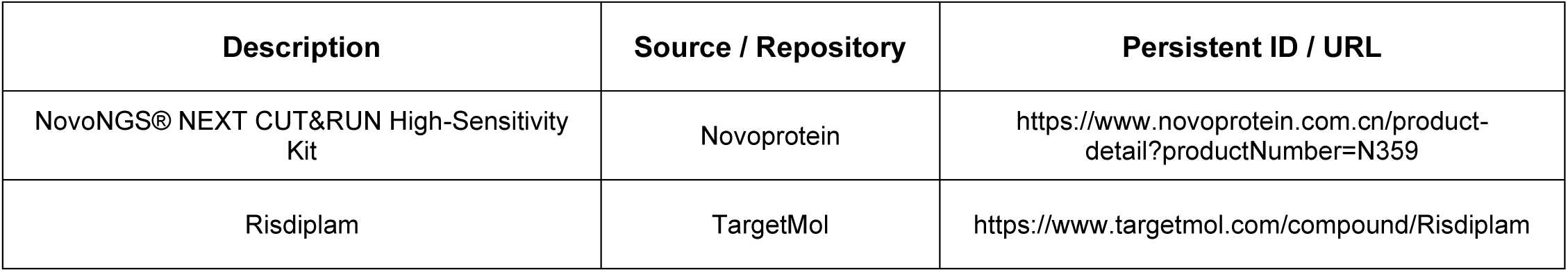

| **Description** | **Source / Repository** | **Persistent ID / URL** |
|---|---|---|
| RNA sequencing data | Gene Expression Omnibus | GSE______ (pending) |
| CUT&RUN sequencing data | Gene Expression Omnibus | GSE356753 |
| snRNA-seq data | Gene Expression Omnibus | GSE356752 |
| **Description** | **Source / Repository** | **Persistent ID / URL** |
| NovoNGS® NEXT CUT&RUN High-Sensitivity Kit | Novoprotein | https://www.novoprotein.com.cn/product-detail?productNumber=N359 |
| Risdiplam | TargetMol | https://www.targetmol.com/compound/Risdiplam |

### ARRIVE GUIDELINES

The ARRIVE guidelines (https://arriveguidelines.org/) are a checklist of recommendations to improve the reporting of research involving animals. Key elements of the study design should be included below to better enable readers to scrutinize the research adequately, evaluate its methodological rigor, and reproduce the methods or findings.

## Experiment 1: To determine the effect of AAV9-DreAM-caMRTFA in wildtype mice (Data in Figure 3) Study Design

| **Groups** | **Sex** | **Age** | **Number (prior to experiment)** | **Number (after termination)** | **Littermates (Yes/No)** | **Other description** |
|---|---|---|---|---|---|---|
| Adult WT C57BL/6J + No AAV | M | 8–10 weeks | 10 | 10 | No | Untreated baseline control for safety model |
| Adult WT C57BL/6J + AAV9-PC (No DreAM) | M | 8–10 weeks | 10 | 7 | No | Positive control (uncontrolled caMRTFA) |
| Adult WT C57BL/6J + AAV9-DreAM + Risdiplam 0 mg/kg/day | M | 8–10 weeks | 10 | 10 | No | Systemic safety model, vehicle control |
| Adult WT C57BL/6J + AAV9-DreAM + Risdiplam 10 mg/kg/day | M | 8–10 weeks | 10 | 10 | No | Systemic safety model, medium dose |
| Adult WT C57BL/6J + AAV9-DreAM + Risdiplam 25 mg/kg/day | M | 8–10 weeks | 10 | 10 | No | Systemic safety model, high dose |

### Sample Size

Sample sizes were determined based on a priori power calculations (G*Power 3.1) and preliminary data. To detect a ≥15% difference in primary endpoints with an estimated standard deviation of 10%, a minimum of 6–7 mice per group was required to achieve 80% statistical power at an α level of 0.05.

The chosen sample sizes align with established standards for murine cardiac models and adhere to the 3Rs principles to minimize animal usage while ensuring statistical validity and reproducibility.

### Inclusion Criteria

Healthy adult male C57BL/6J mice (8–10 weeks) assigned to the untreated baseline control group, or those receiving successful AAV9 vector delivery and completing the full Risdiplam administration regimen (where applicable), were included in the final analysis.

### Exclusion Criteria

Mice experiencing technical injection failure, accidental non-experimental deaths, or severe non-cardiac complications were excluded prior to analysis.

### Randomization

Adult male C57BL/6J mice were randomly assigned to treatment or control groups using a computer-generated random number sequence (Microsoft Excel).

### Blinding

Researchers administering AAV or Risdiplam were aware of group allocations. All downstream outcome assessments—including echocardiographic measurements, histological fibrosis quantification, and immunofluorescence cell counting—were performed by investigators blinded to group assignments.

## Experiment 2: To determine the effect of AAV9-DreAM-caMRTFA in *Lmna* CKO mice (Data in Figure 4-5) Study Design

| **Groups** | **Sex** | **Age** | **Number (prior to experiment)** | **Number (after termination)** | **Littermates (Yes/No)** | **Other description** |
|---|---|---|---|---|---|---|
| Control Littermates (*Lmna<sup>F/F</sup>*) | M/F | P1–P21 | 11 | 11 | Yes | Normal baseline control for CKO DCM model |
| CKO (*Myh6-Cre; Lmna<sup>F/F</sup>*) + Untreated (No AAV) | M/F | P1–P21 | 15 | 11 | Yes | Untreated CKO baseline |
| CKO (*Myh6-Cre; Lmna<sup>F/F</sup>*) + AAV9-DreAM + Risdiplam 0 mg/kg/day | M/F | P1–P21 | 15 | 11 | Yes | Neonatal DCM model, AAV vehicle control |
| CKO (*Myh6-Cre; Lmna<sup>F/F</sup>*) + AAV9-DreAM + Risdiplam 2 mg/kg/day | M/F | P1–P21 | 15 | 11 | Yes | Neonatal DCM model, low-dose treatment |
| CKO (*Myh6-Cre; Lmna<sup>F/F</sup>*) + AAV9-DreAM + Risdiplam 10 mg/kg/day | M/F | P1–P21 | 12 | 11 | Yes | Neonatal DCM model, high-dose treatment |

### Sample Size

Sample sizes were determined based on a priori power calculations (G*Power 3.1) and preliminary data. To detect a ≥15% difference in primary endpoints with an estimated standard deviation of 10%, a minimum of 6 mice per group was required to achieve 80% statistical power at an α level of 0.05. The chosen sample sizes align with established standards for murine cardiac models and adhere to the 3Rs principles to minimize animal usage while ensuring statistical validity and reproducibility.

### Inclusion Criteria

Neonatal pups (P1–P21) with verified genotypes (*Lmna^F/F^* or *Myh6-Cre; Lmna^F/F^*) were included in the final analysis if they were either assigned to the control/untreated groups or received successful AAV9 vector delivery and completed the full Risdiplam (or vehicle) administration regimen.

### Exclusion Criteria

Neonatal pups experiencing technical injection failure, accidental non-experimental deaths, or severe non-cardiac complications were excluded prior to analysis.

### Randomization

CKO (*Myh6-Cre; Lmna^F/F^*) littermate pups were randomly assigned to the untreated, AAV vehicle control (0 mg/kg/day Risdiplam), or Risdiplam treatment groups (2 or 10 mg/kg/day) using a computer-generated random number sequence (Microsoft Excel), whereas *Lmna^F/F^* littermates served as genotype-matched healthy controls.

## References

1. Parmacek MS. Myocardin-related transcription factors: critical coactivators regulating cardiovascular development and adaptation. Circ Res. 2007;100:633–44.

2. Guo Y and Pu WT. Cardiomyocyte Maturation: New Phase in Development. Circ Res. 2020;126:1086–1106.

3. Guo Y, Cao Y, Jardin BD, Sethi I, Ma Q, Moghadaszadeh B, Troiano EC, Mazumdar N, Trembley MA, Small EM, Yuan GC, Beggs AH and Pu WT. Sarcomeres regulate murine cardiomyocyte maturation through MRTF-SRF signaling. Proc Natl Acad Sci U S A. 2021;118.

4. Guo Y, Cao Y, Jardin BD, Zhang X, Zhou P, Guatimosim S, Lin J, Chen Z, Zhang Y, Mazumdar N, Lu F, Ma Q, Lu Y-W, Zhao M, Wang D-Z, Dong E and Pu WT. Ryanodine receptor 2 (RYR2) dysfunction activates the unfolded protein response and perturbs cardiomyocyte maturation. Cardiovascular Research. 2023;119:221–235.

5. Guo Y and Pu WT. Genetic Mosaics for Greater Precision in Cardiovascular Research. Circulation Research. 2018;123:27–29.

6. Parlakian A, Charvet C, Escoubet B, Mericskay M, Molkentin JD, Gary-Bobo G, De Windt LJ, Ludosky MA, Paulin D, Daegelen D, Tuil D and Li Z. Temporally controlled onset of dilated cardiomyopathy through disruption of the SRF gene in adult heart. Circulation. 2005;112:2930–9.

7. Ho CY, Jaalouk DE, Vartiainen MK and Lammerding J. Lamin A/C and emerin regulate MKL1-SRF activity by modulating actin dynamics. Nature. 2013;497:507–11.

8. Le Dour C, Chatzifrangkeskou M, Macquart C, Magiera MM, Peccate C, Jouve C, Virtanen L, Heliö T, Aalto-Setälä K, Crasto S, Cadot B, Cardoso D, Mougenot N, Adesse D, Di Pasquale E, Hulot JS, Taimen P, Janke C and Muchir A. Actin-microtubule cytoskeletal interplay mediated by MRTF-A/SRF signaling promotes dilated cardiomyopathy caused by LMNA mutations. Nat Commun. 2022;13:7886.

9. Badorff C, Seeger FH, Zeiher AM and Dimmeler S. Glycogen synthase kinase 3beta inhibits myocardin-dependent transcription and hypertrophy induction through site-specific phosphorylation. Circ Res. 2005;97:645–54.

10. Xing W, Zhang TC, Cao D, Wang Z, Antos CL, Li S, Wang Y, Olson EN and Wang DZ. Myocardin induces cardiomyocyte hypertrophy. Circ Res. 2006;98:1089–97.

11. Liao XH, Wang N, Liu QX, Qin T, Cao B, Cao DS and Zhang TC. Myocardin-related transcription factor-A induces cardiomyocyte hypertrophy. IUBMB Life. 2011;63:54–61.

12. Zhang X, Azhar G, Chai J, Sheridan P, Nagano K, Brown T, Yang J, Khrapko K, Borras AM, Lawitts J, Misra RP and Wei JY. Cardiomyopathy in transgenic mice with cardiac-specific overexpression of serum response factor. Am J Physiol Heart Circ Physiol. 2001;280:H1782–92.

13. Kuwahara K, Kinoshita H, Kuwabara Y, Nakagawa Y, Usami S, Minami T, Yamada Y, Fujiwara M and Nakao K. Myocardin-related transcription factor A is a common mediator of mechanical stress- and neurohumoral stimulation-induced cardiac hypertrophic signaling leading to activation of brain natriuretic peptide gene expression. Mol Cell Biol. 2010;30:4134–48.

14. Trembley MA, Quijada P, Agullo-Pascual E, Tylock KM, Colpan M, Dirkx RA, Jr., Myers JR, Mickelsen DM, de Mesy Bentley K, Rothenberg E, Moravec CS, Alexis JD, Gregorio CC, Dirksen RT, Delmar M and Small EM. Mechanosensitive Gene Regulation by Myocardin-Related Transcription Factors Is Required for Cardiomyocyte Integrity in Load-Induced Ventricular Hypertrophy. Circulation. 2018;138:1864–1878.

15. Luo L, Jea JD, Wang Y, Chao PW and Yen L. Control of mammalian gene expression by modulation of polyA signal cleavage at 5’ UTR. Nat Biotechnol. 2024;42:1454–1466.

16. Chen Z, Yang L, Zhang Y, Li J, Yang Y, Li Y, Fan L, Chen W, Miao L, Liu J, Chen G, Wang Z, Li Y, Gao F, Zhou J, Zheng L, Zhang Y, Zhao D, Pu WT, Yang K, Dong E and Guo Y. The drug-elicitable alternative splicing module for tunable vector expression in the heart. Nat Cardiovasc Res. 2025;4:938–955.

17. Hou Q, Oleynikov M, Mei X, Dong L, Hagen T and Jaffrey SR. A portable poison exon for small-molecule control of mammalian gene expression. Nat Methods. 2025;22:2337–2348.

18. Mendel M, Schwarz D, Sun T, Tan S, Franceschetti A, Majcher D, Lang S, Venetz D, Ratni H, Jagasia R, Ebeling M, Roudnicky F and Schukur L. Tunable gene control via RNA splicing with a clinically approved small molecule. Nat Commun. 2026;17.

19. Zhang Y, Yang Y, Liu Z, Li Y, Xue Y, Zhang Z, Chen G, Liu J, He M, Lu T, Zhang Y, Zhao D, Yang K, Miao L, Gao F and Guo Y. The DreAM-plus integrative RNA switch enhances transient AAV expression and reduces side effects of gene editing. Mol Ther. 2026;34:6441–6455.

20. Ratni H, Ebeling M, Baird J, Bendels S, Bylund J, Chen KS, Denk N, Feng Z, Green L, Guerard M, Jablonski P, Jacobsen B, Khwaja O, Kletzl H, Ko CP, Kustermann S, Marquet A, Metzger F, Mueller B, Naryshkin NA, Paushkin SV, Pinard E, Poirier A, Reutlinger M, Weetall M, Zeller A, Zhao X and Mueller L. Discovery of Risdiplam, a Selective Survival of Motor Neuron-2 ( SMN2) Gene Splicing Modifier for the Treatment of Spinal Muscular Atrophy (SMA). J Med Chem. 2018;61:6501–6517.

21. Poirier A, Weetall M, Heinig K, Bucheli F, Schoenlein K, Alsenz J, Bassett S, Ullah M, Senn C, Ratni H, Naryshkin N, Paushkin S and Mueller L. Risdiplam distributes and increases SMN protein in both the central nervous system and peripheral organs. Pharmacol Res Perspect. 2018;6:e00447.

22. Sutton ER, Beauvais A, Yaworski R, McMillan HJ and Kothary R. Maternal-Fetal Administration of Risdiplam Partially Rescues the SMNΔ7 Mouse Model of Spinal Muscular Atrophy. Ann Neurol. 2026;100:584–599.

23. Wang Z, Wu J, Lv Z, Liang P, Li Q, Li Y and Guo Y. LMNA-related cardiomyopathy: From molecular pathology to cardiac gene therapy. J Adv Res. 2025;77:443–464.

24. Sun Y, Guo C, Chen Z, Lin J, Yang L, Zhang Y, Wu C, Zhao D, Jardin B, Pu WT, Zhao M, Dong E, Hu X, Zhang S and Guo Y. Non-Cell-Autonomous Cardiomyocyte Regulation Complicates Gene Supplementation Therapy for Lmna-Associated Cardiac Defects in Mice. JACC Basic Transl Sci. 2024;9:1308–1325.

25. Swift J, Ivanovska IL, Buxboim A, Harada T, Dingal PC, Pinter J, Pajerowski JD, Spinler KR, Shin JW, Tewari M, Rehfeldt F, Speicher DW and Discher DE. Nuclear lamin-A scales with tissue stiffness and enhances matrix-directed differentiation. Science. 2013;341:1240104.

26. Esnault C, Stewart A, Gualdrini F, East P, Horswell S, Matthews N and Treisman R. Rho-actin signaling to the MRTF coactivators dominates the immediate transcriptional response to serum in fibroblasts. Genes Dev. 2014;28:943–58.

27. Agah R, Frenkel PA, French BA, Michael LH, Overbeek PA and Schneider MD. Gene recombination in postmitotic cells. Targeted expression of Cre recombinase provokes cardiac-restricted, site-specific rearrangement in adult ventricular muscle in vivo. J Clin Invest. 1997;100:169–79.

28. Kim Y and Zheng Y. Generation and characterization of a conditional deletion allele for Lmna in mice. Biochem Biophys Res Commun. 2013;440:8–13.

29. Burridge PW, Matsa E, Shukla P, Lin ZC, Churko JM, Ebert AD, Lan F, Diecke S, Huber B, Mordwinkin NM, Plews JR, Abilez OJ, Cui B, Gold JD and Wu JC. Chemically defined generation of human cardiomyocytes. Nat Methods. 2014;11:855–60.

30. Bai B, Li J, Wang Z, Yang Y, He J, Chen G, Zhang Y, Qi Y, Wan Z, Cai L, Wang R, Wang K, Zhao D, Zhang J, Huang W, Xu RX, Sun M, Han X, Liu Y, Zhang D, Zhu W, Liu J and Guo Y. Neural Organoids Protect Engineered Heart Tissues From Glucolipotoxicity by Transferring Versican in a Co-Culture System. Cell Prolif. 2026;59:e70070.

31. Miralles F, Posern G, Zaromytidou AI and Treisman R. Actin dynamics control SRF activity by regulation of its coactivator MAL. Cell. 2003;113:329–42.

32. Morita T, Mayanagi T and Sobue K. Dual roles of myocardin-related transcription factors in epithelial mesenchymal transition via slug induction and actin remodeling. J Cell Biol. 2007;179:1027–42.

33. Sivaramakrishnan M, McCarthy KD, Campagne S, Huber S, Meier S, Augustin A, Heckel T, Meistermann H, Hug MN, Birrer P, Moursy A, Khawaja S, Schmucki R, Berntenis N, Giroud N, Golling S, Tzouros M, Banfai B, Duran-Pacheco G, Lamerz J, Hsiu Liu Y, Luebbers T, Ratni H, Ebeling M, Cléry A, Paushkin S, Krainer AR, Allain FH and Metzger F. Binding to SMN2 pre-mRNA-protein complex elicits specificity for small molecule splicing modifiers. Nat Commun. 2017;8:1476.

34. Wang J, Schultz PG and Johnson KA. Mechanistic studies of a small-molecule modulator of SMN2 splicing. Proc Natl Acad Sci U S A. 2018;115:E4604–E4612.

35. Tang Z, Akhter S, Ramprasad A, Wang X, Reibarkh M, Wang J, Aryal S, Thota SS, Zhao J, Douglas JT, Gao P, Holmstrom ED, Miao Y and Wang J. Recognition of single-stranded nucleic acids by small-molecule splicing modulators. Nucleic Acids Res. 2021;49:7870–7883.

36. Campagne S, Boigner S, Rüdisser S, Moursy A, Gillioz L, Knörlein A, Hall J, Ratni H, Cléry A and Allain FH. Structural basis of a small molecule targeting RNA for a specific splicing correction. Nat Chem Biol. 2019;15:1191–1198.

37. Malard F, Wolter AC, Marquevielle J, Morvan E, Ecoutin A, Rüdisser SH, Allain FHT and Campagne S. The diversity of splicing modifiers acting on A-1 bulged 5’-splice sites reveals rules for rational drug design. Nucleic Acids Res. 2024;52:4124–4136.

38. Izumo S, Lompré AM, Matsuoka R, Koren G, Schwartz K, Nadal-Ginard B and Mahdavi V. Myosin heavy chain messenger RNA and protein isoform transitions during cardiac hypertrophy. Interaction between hemodynamic and thyroid hormone-induced signals. J Clin Invest. 1987;79:970–7.

39. Bedada FB, Chan SS, Metzger SK, Zhang L, Zhang J, Garry DJ, Kamp TJ, Kyba M and Metzger JM. Acquisition of a quantitative, stoichiometrically conserved ratiometric marker of maturation status in stem cell-derived cardiac myocytes. Stem Cell Reports. 2014;3:594–605.

40. Li L, Wan Z, Wang R, Zhao Y, Ye Y, Yang P, Qi Y, Jiang W, Cai L and Zhang D. Generation of high-performance human cardiomyocytes and engineered heart tissues from extended pluripotent stem cells. Cell Discov. 2022;8:105.

41. Wan Z, Wen S, Zheng R, Li L, Jiang W and Zhang D. Protocol for differentiating cardiomyocytes and generating engineered heart tissues from human feeder-free extended pluripotent stem cells. STAR Protoc. 2025;6:103576.

42. Skene PJ, Henikoff JG and Henikoff S. Targeted in situ genome-wide profiling with high efficiency for low cell numbers. Nat Protoc. 2018;13:1006–1019.

43. Xiong Y, Bedi K, Berritt S, Attipoe BK, Brooks TG, Wang K, Margulies KB and Field J. Targeting MRTF/SRF in CAP2-dependent dilated cardiomyopathy delays disease onset. JCI Insight. 2019;4.

44. Tan CY, Chan PS, Tan H, Tan SW, Lee CJM, Wang JW, Ye S, Werner H, Loh YJ, Lee YL, Ackers-Johnson M, Foo RSY and Jiang J. Systematic in vivo candidate evaluation uncovers therapeutic targets for LMNA dilated cardiomyopathy and risk of Lamin A toxicity. J Transl Med. 2023;21:690.

45. Guo Y, Jardin BD, Zhou P, Sethi I, Akerberg BN, Toepfer CN, Ai Y, Li Y, Ma Q, Guatimosim S, Hu Y, Varuzhanyan G, VanDusen NJ, Zhang D, Chan DC, Yuan G-C, Seidman CE, Seidman JG and Pu WT. Hierarchical and stage-specific regulation of murine cardiomyocyte maturation by serum response factor. Nature Communications. 2018;9.

46. Kort EJ, Sayed N, Liu C, Mondéjar-Parreño G, Forsberg J, Eugster E, Wu SM, Wu JC and Jovinge S. Olmesartan Restores LMNA Function in Haploinsufficient Cardiomyocytes. Circulation. 2025;151:1436–1448.

47. Mortazavi A, Williams BA, McCue K, Schaeffer L and Wold B. Mapping and quantifying mammalian transcriptomes by RNA-Seq. Nat Methods. 2008;5:621–8.

48. Butterfield GL, Reisman SJ, Iglesias N and Gersbach CA. Gene regulation technologies for gene and cell therapy. Mol Ther. 2025;33:2104–2122.

49. Song C, Liu J, Wang Q, Zhu P, Xu J, Zhou Y, Lin Z, Xin X, Hu W, Li Z, Chen S, Zhang Y, Li S, Li J, Wang Y, Luo J, Jia X, Yuan N, Wang L, Ye GJ, Wang Y and Wu Z. Challenging the more-is-better dogma: A precision-optimized AAV gene therapy for SMA. Mol Ther. 2026;34:3783–3804.

50. Ross PD, Gadalla KKE, Thomson SR, Selfridge J, Bahey NG, Benito J, Burstein SR, McMinn R, Bolon B, Hector RD and Cobb SR. Self-regulating gene therapy ameliorates phenotypes and overcomes gene dosage sensitivity in a mouse model of Rett syndrome. Sci Transl Med. 2025;17:eadq3614.

